# MDMA activates an amygdala ensemble that enhances social approach and fear extinction but not reward

**DOI:** 10.64898/2026.12.21.775750

**Authors:** Austen B. Casey, Hiroaki Sacai, Daniel Ryskamp Rijsketic, Wesley J. Zhao, Nicholas R. Wall, Jinhee Baek, Mehrdad Shamloo, Robert C. Malenka, Boris D. Heifets

## Abstract

The psychoactive drug (±)-3,4-methylenedioxymethamphetamine (MDMA) has shown rapid, durable symptom relief in clinical trials for the treatment of post-traumatic stress disorder (PTSD), through mechanisms thought to involve MDMA-enhanced sociability and fear extinction. Convergent clinical and preclinical data implicate the amygdala in PTSD pathophysiology as well as MDMA-evoked sociability and fear extinction. These findings led us to ask whether the neural substrates mediating MDMA-evoked sociability and fear extinction are distinct. Here, we used whole-brain neural activity mapping and activity-dependent chemogenetic strategies in TRAP2^+/-^ mice to identify and selectively manipulate MDMA-activated neurons in the basolateral amygdala (BLA^MDMA^). Our results show that MDMA-elicited social approach is abolished by chemogenetic inhibition and recapitulated by chemogenetic excitation of BLA^MDMA^ neurons in an ensemble-specific manner. We found that MDMA sex-dependently modulated fear extinction, evidenced by enhanced fear extinction in males and impaired extinction learning in females. Chemogenetic manipulation of the prosocial BLA^MDMA^ ensemble recapitulated these male-specific effects. In males, activation of BLA^MDMA^ neurons by MDMA was necessary to durably attenuate cue-induced threat responses, while excitation of BLA^MDMA^ neurons enhanced within-session fear extinction. BLA^MDMA^ ensemble excitation had no significant effects in fear-conditioned female animals. Notably, BLA^MDMA^ neurons showed behavioral specificity for social approach and fear extinction, as chemogenetic excitation did not impact exploratory or reward-like behaviors. These data provide the first evidence that MDMA activates a specific neural ensemble that is necessary and sufficient for social approach in mice, and that this ensemble also contributes to fear extinction in a sex-dependent manner.

## INTRODUCTION

The prosocial effects of MDMA in humans, which include enhanced feelings of closeness, trust, and openness toward others, are believed to contribute to its potential transdiagnostic application in psychiatric conditions spanning post-traumatic stress disorder (PTSD), autism spectrum disorder, and alcohol use disorder [1–4]. It is also documented that MDMA attenuates threat responses in humans [5,6], effects that may also contribute to its therapeutic benefit [7]. Potentially linking these two processes, a study in healthy volunteers reported that the intensity of self-reported prosocial feelings following MDMA administration correlated with enhanced fear extinction retention one day later [6]. This finding may indicate a common neural substrate underlying the prosocial and fear extinction effects of MDMA.

Both MDMA-evoked sociability and extinction retention can be effectively modeled in mice [8,9], providing a tractable experimental system for studying the underlying neural mechanisms of these behaviors. Studies in humans and mice implicate the basolateral amygdala (BLA) in MDMA-evoked sociability and fear extinction [9,10,5,11], consistent with its established roles in social cognition [12,13], and fear memory modulation [14–16]. Notably, the BLA contains heterogeneous neural populations distinguished by genetic identity, spatial distribution, and valence-encoding that support distinct behaviors, including social interaction, fear extinction, and reward [17–19,19]. Because drugs can recruit discrete neural ensembles within a brain region [20], activity-dependent genetic tagging offers a way to capture and control specific neurons activated during the MDMA experience. Using this technique, we directly test the hypothesis that MDMA activates a specific BLA ensemble that dually contributes to MDMA-evoked sociability and fear extinction.

Using brain-wide mapping of cFos, an immediate early gene that reports temporally integrated neural activity [21,22], we confirm MDMA-mediated activation of the BLA. We then harness this signaling cascade using TRAP2 (Targeted Recombination in Active Populations, Fos-2A-iCre^ERT2^) mice in combination with local injection of Cre-dependent adeno-associated viruses encoding designer receptors exclusively activated by designer drugs (DREADDs) [23,24] to capture and control MDMA-activated neural substrates in the BLA. Here, we demonstrate that MDMA-activated BLA (BLA^MDMA^) neurons represent a specific neural ensemble that is both necessary and sufficient for the prosocial and sex-dependent fear extinction effects of MDMA, without promoting reward-like behavior.

## MATERIALS AND METHODS

Additional methodological and statistical details are provided in the Supplemental Information.

### Animals

Adult C57BL/6J (WT) mice (The Jackson Laboratory, Bar Harbor, ME) were crossed with TRAP2^+/+^ mice to give heterozygous experimental animals, maintained in an SPF facility (20–23 °C, 30–70% humidity) on a 12 h light:dark cycle and housed 2–5 per cage with *ad libitum* access to food and water. All procedures complied with the Guide for the Care and Use of Laboratory Animals [25] and were approved by Stanford University’s Institutional Animal Care and Use Committee (protocols: 10322 and 33833).

### Stereotactic placement of viruses and cannulae

Surgery was performed on TRAP2^+/-^ mice under isoflurane anesthesia with pre-incision analgesia. Adeno-associated viruses were diluted in 1x PBS and 250 nL delivered at 100 nL/min into the intermediate BLA (AP: -1.82, ML: 3.00, DV: -4.45 in [26]). Viral injections were bilateral for chemogenetics and unilateral (right hemisphere) for photometry. For photometry, a 1:1 viral cocktail of GCaMP8m and sRGECO was injected, and a fiber-optic cannula (400 µm core; NA=0.66) was placed 70 µm dorsal to the injection site. Viral vector usage was approved by Stanford University’s Institutional Biosafety Committee (protocol # 6139-BH0526).

### Chemicals

Racemic MDMA HCl and cocaine were prepared in saline, deschloroclozapine (DCZ) in saline with 2% DMSO (v/v), and 4-hydroxytamoxifen (4-OHT) in 80:20 sunflower:castor oil. All compounds were injected i.p. DCZ was administered at 0.01 mg/kg for chemogenetic inhibition and 0.1 mg/kg for chemogenetic excitation.

### TRAPing

All TRAP2^+/-^ mice were weighed and transferred to a fresh cage to habituate for 1–3 days with familiar cage mates. TRAPing commenced by injecting cage mates sequentially with 7.5 mg/kg (±)-MDMA and 50 mg/kg 4-OHT, after which they were returned to the original vivarium rack position (handling time of approximately 5 min/cage) and left undisturbed. Vivarium access was limited for at least 2 hours before and 18 hours after TRAPing.

### Behavioral procedures

On the day of experimentation, animals were habituated to a holding area adjacent to the testing room for at least 1 hour prior to handling. Experimentation occurred during light hours (8:00–19:00). Social preference was assessed in a three-chamber apparatus comprising a 15 min habituation session with two empty wire cages, followed by a 35 min test session with a cupped age- and sex-matched conspecific (WT) and a cupped novel object. Chamber times were scored by EthoVision XT 17 (Noldus), and the preference index was calculated as [(novel mouse time − novel object time) / (novel mouse time + novel object time)] × 100. If an animal did not exit the center chamber during habituation, or their preference index during habituation with two empty wire cages exceeded 80% or fell below −80%, their preference data from the 35 min test session was excluded.

Delay fear conditioning followed an ABA design. Acquisition (day 1, context A) comprised a 180 sec baseline followed by four conditioned stimulus (CS) presentations (30 s, 4.5 kHz, 80–85 dB) co-terminating with an unconditioned stimulus (US, 1 sec, 0.7 mA foot shock); groups were assigned to balance acquisition rate and CS-evoked freezing. On day 3, mice were injected and isolated for 30 min (WT, hM4DGi) or 5 min (hM3DGq) before extinction training in context B (180 sec baseline, 20 CS). Extinction retention (context B) and fear renewal (context A) were tested on days 4 and 25. Freezing was quantified by an observer blinded to treatment (FreezeFrame5, 1 sec bout threshold).

### Immunofluorescence procedures

Viral targeting was validated in vibratome sections immunolabeled with anti-GFP and anti-RFP antibodies. Whole-brain cFos activity mapping was performed as previously described [27] with modification: mice received saline or MDMA, were perfused 2 hours later, and brains were immunolabeled for cFos, cleared using iDISCO+, imaged by light-sheet microscopy, registered to the Allen Mouse Brain Common Coordinate Framework version 3 (CCFv3) [28], and analyzed voxel-wise [29–32]. Male and female datasets were labeled with different cFos antibodies and processed separately, with sample sizes of 10/group (males) or 10 saline/8 MDMA (females).

### Fiber photometry

Dual-color photometry used a 1:1 cocktail of Cre-dependent FLEX-GCaMP8m and Cre-OFF FLEX-OFF-sRGECO, allowing simultaneous recording from BLA^MDMA^ neurons and the anti-ensemble in the same animal. Signal acquisition, motion correction, and binning were performed like our previous report [33].

### Statistics

Behavioral data were analyzed using Prism 10.5 (GraphPad Software Inc., CA, USA) to perform Welch’s unpaired t-tests, paired t-tests, two- and three-way ANOVAs, and *post hoc* tests as described in figure legends and **Supplemental Table S1**. Social preference for the hM3DGq ensemble cohort, in which a subset of mice was tested under both treatments (crossover), was analyzed in R 4.3.3 using a linear mixed-effects model with animal as a random intercept (lme4, lmerTest; Kenward-Roger df) and Bonferroni-corrected *post hoc* tests. Statistical approaches for whole-brain activity mapping and fiber photometry are described in the Supplemental Information. Significance was determined using a threshold of p < 0.05, and statistical trends are shown where p < 0.1. Data are presented as mean ± SEM with individual datapoints shown, and sample sizes are detailed in figure legends.

## RESULTS

The prosocial effects of MDMA in mice are commonly modeled using a three-chamber social preference assay [34,35] in which mice choose between a cupped age- and sex-matched conspecific and a cupped novel object (**Fig. 1A**). Consistent with prior work [8,10,36,37], 7.5 mg/kg MDMA (i.p.) acutely enhanced social preference in wild-type (WT) mice independent of sex (**Fig. 1A**, MDMA main effect, F_(1,63)_ = 14.10, *p* = 0.0004; Sex main effect, F_(1,63)_ = 0.968, *p* = 0.329; MDMA × Sex, F_(1,63)_ = 0.018, *p* = 0.895). This dose was used throughout the study as a selectively prosocial dose, based on prior evidence that MDMA enhanced social behavior at doses below those eliciting hyperlocomotion or drug reward [8]. To confirm BLA activation at this dose [38,39], group-housed male WT mice received saline or MDMA in the home cages and were transcardially perfused two hours later. Whole brains were immunofluorescently labeled for cFos, optically cleared with iDISCO+, and imaged by light-sheet microscopy (**Fig. 1B**). We performed brain-wide voxel-wise analysis of cFos immunofluorescence using UNRAVEL, an image analysis pipeline developed in our lab [27]. MDMA increased relative cFos-IF in the BLA (*t*_(18)_ = 8.988, *p* < 0.0001), ventral striatum, and prefrontal, insular, and sensory cortices (**Fig. 1C–E, Supplemental Table 2**). In an independent cohort of female mice labeled using a different cFos antibody, we similarly observed increased relative cFos-IF in the BLA (**Fig. 1E–F**; *t*_(16)_ = 5.655, *p* < 0.0001, **Supplemental Table 2**).

**Figure 1.**
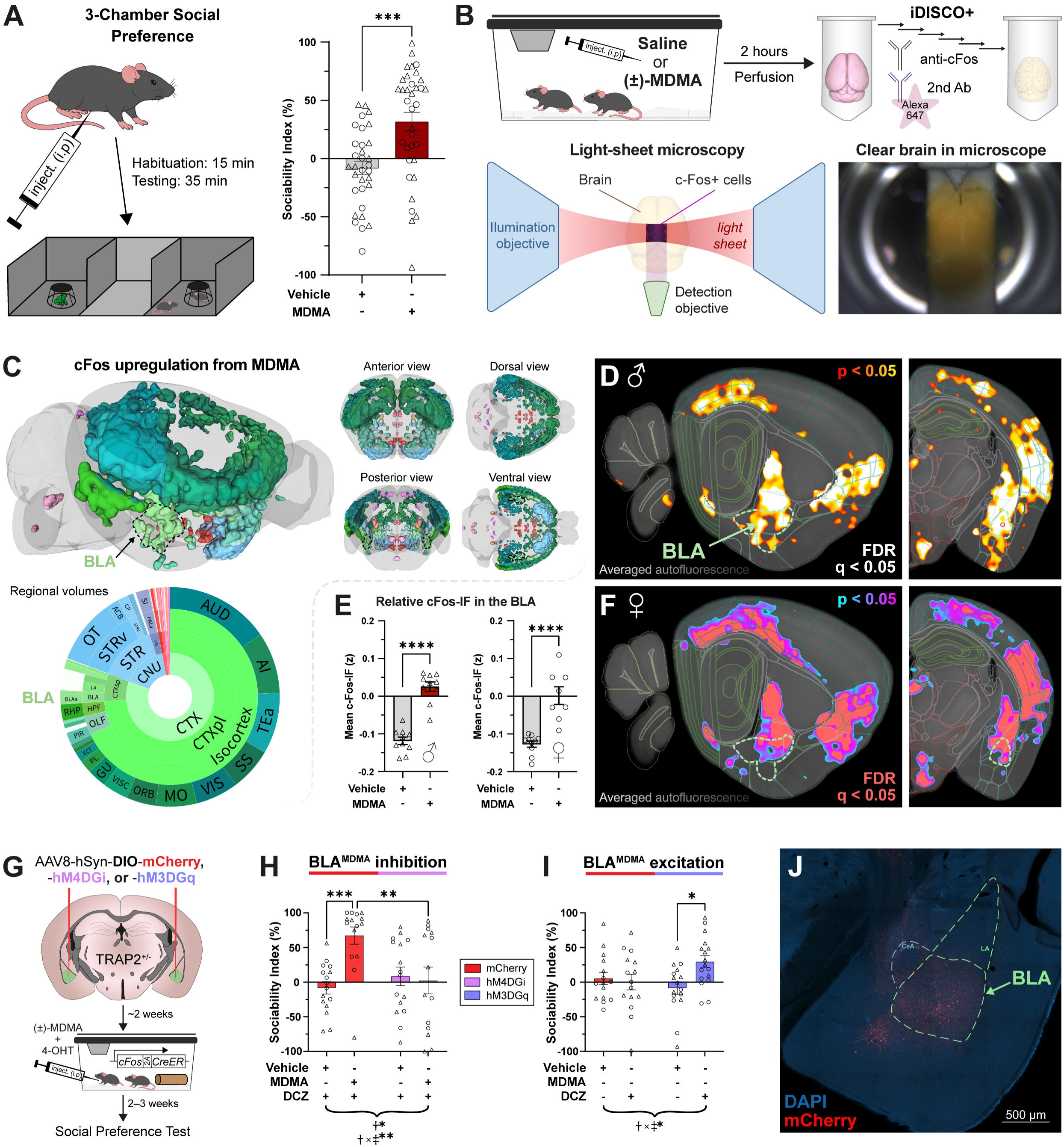
Identification of MDMA-activated basolateral amygdala neurons that are necessary and sufficient for MDMA-evoked social preference. (**A**) Social preference assay diagram and data showing that (±)-MDMA (7.5 mg/kg, i.p.) increased mouse preference for exploring a chamber containing another cupped mouse compared to a novel object (Vehicle: n = 16 M + 16 F; MDMA: n = 21 M + 14 F). (**B**) Experimental workflow for MDMA-evoked whole-brain cFos immunolabeling and iDISCO+ tissue clearing. Whole brains were imaged by light-sheet fluorescence microscopy to acquire 3D volumes of cFos-IF and autofluorescence. (**C**) Spatial distribution of increased cFos-IF in MDMA-treated male mice identified by voxel-wise analysis. Three-dimensional visualizations of hotspots (clusters) surviving FDR correction at q < 0.05 were anatomically colored according to the CCFv3. Because hemispheric data were pooled, cluster maps were mirrored to provide a bilateral representation. The dashed outline denotes the BLA. The sunburst plot summarizes the regional composition of significant clusters by volume (pie angle) across multiple levels of the CCFv3 hierarchy. (**D**) Sagittal and coronal views of the male voxel-wise analysis comparing background-subtracted, z-scored, hemisphere-averaged, and smoothed cFos-IF images from MDMA- and saline-treated mice in 30 µm CCFv3 atlas space. Uncorrected voxels at p < 0.05 and FDR-significant clusters at q < 0.05 are shown as indicated. Cohort-averaged atlas-aligned autofluorescence is shown in the background with the CCFv3 wireframe overlay to illustrate anatomical alignment. Images were resampled at higher resolution for visualization. (**E**) Mean z-scored cFos-IF within the BLA portion of cluster 2 in males and females (Vehicle: n = 10 M, n = 10 F; MDMA: n = 10 M, n = 8 F). (**F**) Sagittal and coronal views of the corresponding female voxel-wise analysis, displayed as in **D**. Male and female datasets were collected and analyzed independently. (**G**) TRAP2 strategy for activity-dependent labeling and chemogenetic manipulation of MDMA-activated BLA neurons using Cre-dependent mCherry, hM4DGi, or hM3DGq. The stereotactic injection site was guided by the distribution of MDMA-induced cFos upregulation in the BLA (red circle in **D). (H**) Chemogenetic inhibition of BLA^MDMA^ neurons blocked MDMA-induced social preference. mCherry Vehicle vs. MDMA: *t*_(57)_ = 3.926, *p*_*adj*_ = 0.0005; mCherry MDMA vs. hM4DGi MDMA: *t*_(57)_ = 3.266, *p*_*adj*_ = 0.0037 (mCherry Vehicle: n = 8 M + 8 F; mCherry MDMA: n = 8 M + 7 F; hM4DGi Vehicle: n = 8 M + 8 F; hM4DGi MDMA: 8 M + 6 F). (**I**) Chemogenetic excitation of BLA^MDMA^ neurons in the absence of MDMA increased social preference (mCherry Vehicle: n = 8 M + 7 F; mCherry DCZ: n = 7 M + 8 F; hM3DGq Vehicle: n = 9 M + 7 F; hM3DGq DCZ: 9 M + 8 F). (**J**) Representative confocal micrograph from a randomly selected animal showing MDMA-activated neurons expressing mCherry. Abbreviations: cFos-IF, cFos immunofluorescence; FDR, false discovery rate; CCFv3, Allen Mouse Brain Common Coordinate Framework version 3; BLA, basolateral amygdala; BLA^MDMA^, MDMA-activated BLA; DCZ, deschloroclozapine; 4-OHT, 4-hydroxytamoxifen. Individual data points show data from independent mice, indicated by triangles and circles for males and females, respectively. Bars indicate mean ± SEM. Statistical significance is indicated by *p < 0.05, **p < 0.01, ***p < 0.001, ****p < 0.0001 for unpaired t-tests (**E**), two-way ANOVA main effects, interaction terms, and Bonferroni-corrected *post hoc* pairwise comparisons. ^†^main effect of drug (MDMA or DCZ), ^‡^main effect of virus-type, ^×^interaction. Data in **A** is represented as a pairwise comparison since two-way ANOVA indicated only a significant main effect of MDMA.

Given the robust, spatially distinct BLA activation revealed by cFos mapping, we asked whether manipulating BLA^MDMA^ neurons would affect social preference. We used chemogenetics in TRAP2 mice, which afforded activity-dependent recombination via iCre^ERT2^ knocked into the cFos locus in the presence of 4-hydroxytamoxifen (4-OHT) [40,41]. Male and female TRAP2 mice were bilaterally injected in the BLA with Cre-dependent viral constructs for mCherry, the inhibitory DREADD hM4DGi, or the excitatory DREADD hM3DGq (**Fig. 1G**). Two weeks later, “TRAPing” was performed by sequential injection of 7.5 mg/kg MDMA and 50 mg/kg 4-OHT (i.p.) to drive Cre recombination specifically in BLA^MDMA^ neurons. Following at least two weeks of transgene expression, mice received the selective DREADD agonist deschloroclozapine (DCZ) [42] with saline or MDMA (hM4DGi) or alone (hM3DGq) before social preference testing. We observed enhanced social preference in MDMA-treated mCherry controls, but this effect was abolished by chemogenetic inhibition of BLA^MDMA^ neurons (**Fig. 1H**, main effect of MDMA, F_(1,57)_ = 6.398, *p* = 0.0142; MDMA × Virus F_(1,57)_ = 8.835, *p* = 0.0043). While DCZ alone did not affect social preference in mCherry controls, chemogenetic excitation of BLA^MDMA^ neurons recapitulated the prosocial effect of MDMA (**Fig. 1I**, *t*_(59)_ = 2.890, *p*_*adj*_ = 0.0108 following a DCZ × Virus interaction, F_(1,59)_ = 5.164, *p* = 0.0267). Microscopy validated viral targeting of the BLA (**Fig. 1J**).

To determine whether chemogenetically-evoked social preference was specific to the BLA^MDMA^ ensemble, we injected new cohorts of male and female TRAP2 mice with hM3DGq-encoding adenoviruses using a Cre-ON, Cre-OFF approach (**Fig. 2A**). Upon TRAPing, the Cre-ON construct restricted excitatory DREADD expression to the MDMA-activated ensemble, while the Cre-OFF construct restricted expression to neighboring neurons not activated during MDMA exposure (i.e., the anti-ensemble). Chemogenetic excitation of the BLA^MDMA^ ensemble, but not the anti-ensemble, recapitulated the prosocial effect of MDMA (**Fig. 2B**, DCZ × Ensemble interaction, F_(1,50.00)_ = 5.552, *p* = 0.0224; Cre-ON vehicle vs. DCZ, *t*_(49.46)_ = 2.7987, *p*_*adj*_ = 0.0146; Cre-OFF vehicle vs. DCZ, *t*_(50.51)_ = −0.5602, *p*_*adj*_ = 1.0000).

**Figure 2.**
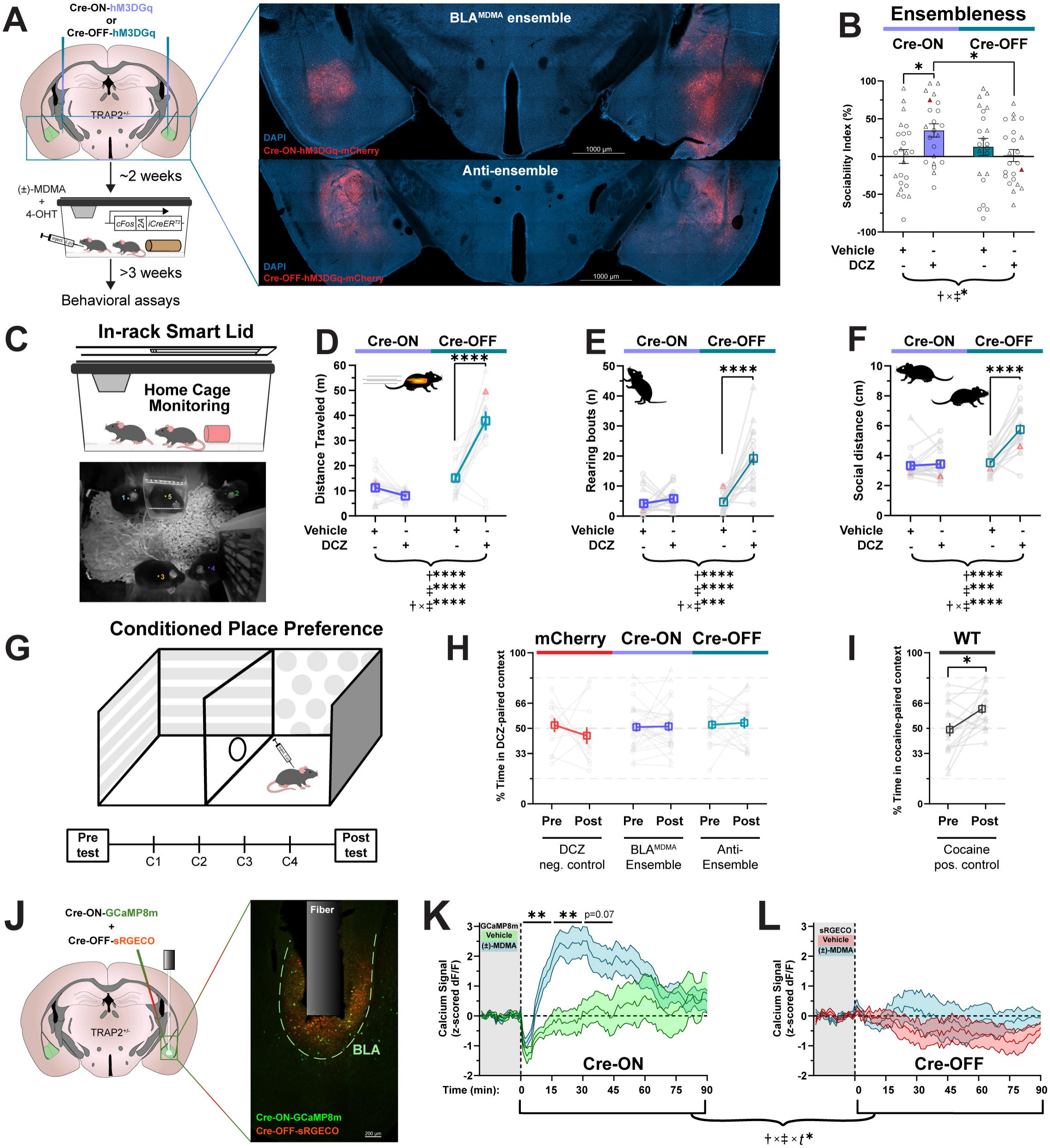
BLA^MDMA^ neurons represent a neural ensemble that is specifically activated by MDMA and enhances social preference but not exploratory behavior or reward-seeking. (**A**) Strategy used to genetically access the BLA^MDMA^ ensemble and corresponding anti-ensemble by Cre-dependent modulation of hM3DGq expression. Representative confocal micrographs depict bilateral expression of either ensemble from randomly selected animals with corresponding behavioral datapoints highlighted in red for **B, D**–**F. (B**) Chemogenetic excitation of the BLA^MDMA^ ensemble, but not the anti-ensemble, enhanced social preference. A subset of mice was tested under both treatments in a counterbalanced crossover design (61 mice, 90 sessions; Cre-ON Vehicle: n = 11 M + 13 F sessions; Cre-ON DCZ: n = 10 M + 12 F; Cre-OFF Vehicle: n = 9 M + 12 F; Cre-OFF DCZ: n = 10 M + 13 F). (**C**) A rack-mounted camera located above the home cage allowed continuous animal-specific center point detection and revealed that chemogenetic excitation of the anti-ensemble specifically increased (**D**) distance traveled, (**E**) rearing bouts, and (**F**) average distance between individual animals (Cre-ON: n = 10 M + 8 F; Cre-OFF: n = 10 M + 8 F). (**G, H**) Daily pairings of vehicle and DCZ (2 days each) in specific contexts did not increase the preference for contexts associated with DCZ administration (mCherry n = 6 M + 6 F; Cre-ON: n = 17 M + 8 F; Cre-OFF: n = 10 M + 8 F), whereas (**I**) cocaine successfully induced place preference in WT mice (n = 16 M). (**J**) Viral injection strategy used to monitor calcium activity in BLA^MDMA^ ensemble and corresponding anti-ensemble, and representative confocal micrograph depicting biosensor expression and cannula placement. Fiber photometry recordings showed that MDMA increased calcium mobilization specifically in the (**K**) GCaMP8m-expressing BLA^MDMA^ ensemble, (**L**) but not in the sRGECO-expressing anti-ensemble (n = 16 mice with both saline and MDMA sessions, 10 M + 6 F). The vertical dashed line shows the injection timepoint. GCaMP8m/Cre-ON and sRGECO/Cre-OFF indicate data associated with the BLA^MDMA^ ensemble and anti-ensemble, respectively. Individual data points are shown as solid or slightly transparent symbols, indicated by triangles and circles for males and females, respectively. In (**B**), each point is one session, so mice tested under both treatments contribute a point to each group. Bars indicate mean ± SEM. Statistical significance is indicated by *p < 0.05, **p < 0.01, ***p < 0.001, ****p < 0.0001 for (**B**) a linear mixed-effects model with animal as a random intercept, (**D**–**F**) two-way repeated measures ANOVA, (**H, I**) paired t-tests, or (**K, L**) three-way ANOVA. Bracketed comparisons represent significant Bonferroni-corrected *post hoc* tests. ^†^main effect of drug (MDMA or DCZ), ^‡^main effect of virus-type, ^*t*^main effect of time, ^×^interaction.

Based on our finding that BLA^MDMA^ neurons uniquely enhanced social preference, we sought to better characterize its behavioral profile in comparison to the anti-ensemble. With a subset of animals from **Fig. 2B**, we used automated, in-rack home cage monitoring [43] to measure exploratory behavior and social distancing between cage mates following vehicle or DCZ administration (**Fig. 2C**). Our results show that the anti-ensemble uniquely promoted locomotion, rearing, and social withdrawal among cage mates (**Fig. 2D–F**, DCZ × Ensemble: F_(1,34)_ = 37.32, *p* < 0.0001, F_(1,34)_ = 18.33, *p* = 0.0001, F_(1,34)_ = 29.77, *p* < 0.0001, for locomotion, rearing, and social withdrawal, respectively). Our prior work identified distinct neural mechanisms underlying the prosocial and rewarding effects of MDMA [8], and others have implicated the BLA in reward-like behavior [16]. Thus, we used conditioned place preference to assess whether BLA^MDMA^ ensemble and anti-ensemble activity diverge in reward-related properties (**Fig. 2G**). Following two daily pairings of vehicle or DCZ, chemogenetic excitation of neither ensemble was associated with place preference (**Fig. 2H**). To confirm that our null finding was not due to the experimental design, we performed a positive control experiment using male WT mice, which displayed place preference following two pairings of 15 mg/kg cocaine (**Fig. 2I**, *t*_(15)_ = 2.760, *p* = 0.0146).

The data presented above in TRAP2 mice are consistent with MDMA-mediated activation of a unique and behaviorally selective neural ensemble. To confirm that MDMA specifically activated the TRAPed ensemble, we used a Cre-ON, Cre-OFF approach to drive calcium biosensor expression in the BLA^MDMA^ ensemble (GCaMP8m) and anti-ensemble (sRGECO) in TRAP2 mice for dual-color fiber photometry (**Fig. 2J**). Consistent with the ensemble-specific prosocial effects of chemogenetic excitation, MDMA increased calcium-dependent fluorescence in the BLA^MDMA^ ensemble but not the anti-ensemble (MDMA × Ensemble × Time F_(2.37,35.57)_ = 4.262, *p* = 0.0170). Pairwise comparisons of area under the curve (AUC) revealed significantly increased GCaMP8m fluorescence in the first two 15 min post-injection intervals (**Fig. 2K, L**, *t*_(15)_ = 4.064, *p*_*adj*_ = 0.0061; *t*_(15)_ = 4.368, *p*_*adj*_ = 0.0033; *t*_(15)_ = 2.851, *p*_*adj*_ = 0.0729 for 0–15, 15–30, and 30–45 min post injection, respectively), similar to previously observed time courses of MDMA action [33].

The BLA is critical for the formation and storage of fear extinction memories [15–17, 36], and MDMA reportedly enhanced fear extinction retention through local action in the BLA [9]. Prior to investigating the role of BLA^MDMA^ neurons in fear extinction, we sought to replicate prior reports in male WT mice [9,45] using a modified ABA-style delay fear conditioning procedure (**Fig. 3A)**. Following fear conditioning in context A, mice were assigned to treatment groups balanced for acquisition rate and CS-responsive freezing. Two days later, mice received saline or MDMA 30 min before extinction training in context B. Extinction retention and fear renewal were tested 24 hours and three weeks later in contexts B and A, respectively. We observed that male mice showed a significant increase in defensive freezing during acquisition (**Fig. 3A**, main effect of Trial Block, F_(2.49, 99.41)_ = 135.1, *p* < 0.0001), and that MDMA attenuated CS-responsive freezing upon extinction training (**Fig. 3A**, MDMA main effect, F_(1, 37)_ = 21.20, *p* < 0.0001; MDMA × Trial Block, F_(2.19, 81.07)_ = 22.20, *p* < 0.0001), enhanced extinction retention 24 hours later (**Fig. 3A**, MDMA main effect, F_(1, 40)_ = 5.02, *p* = 0.0307), and reduced contextual and cued freezing upon fear renewal tested three weeks later (**Fig. 3A**, *t*_(39.32)_ = 2.657, *p* = 0.0113 and *t*_(39.17)_ = 2.399, *p* = 0.0213, respectively).

**Figure 3.**
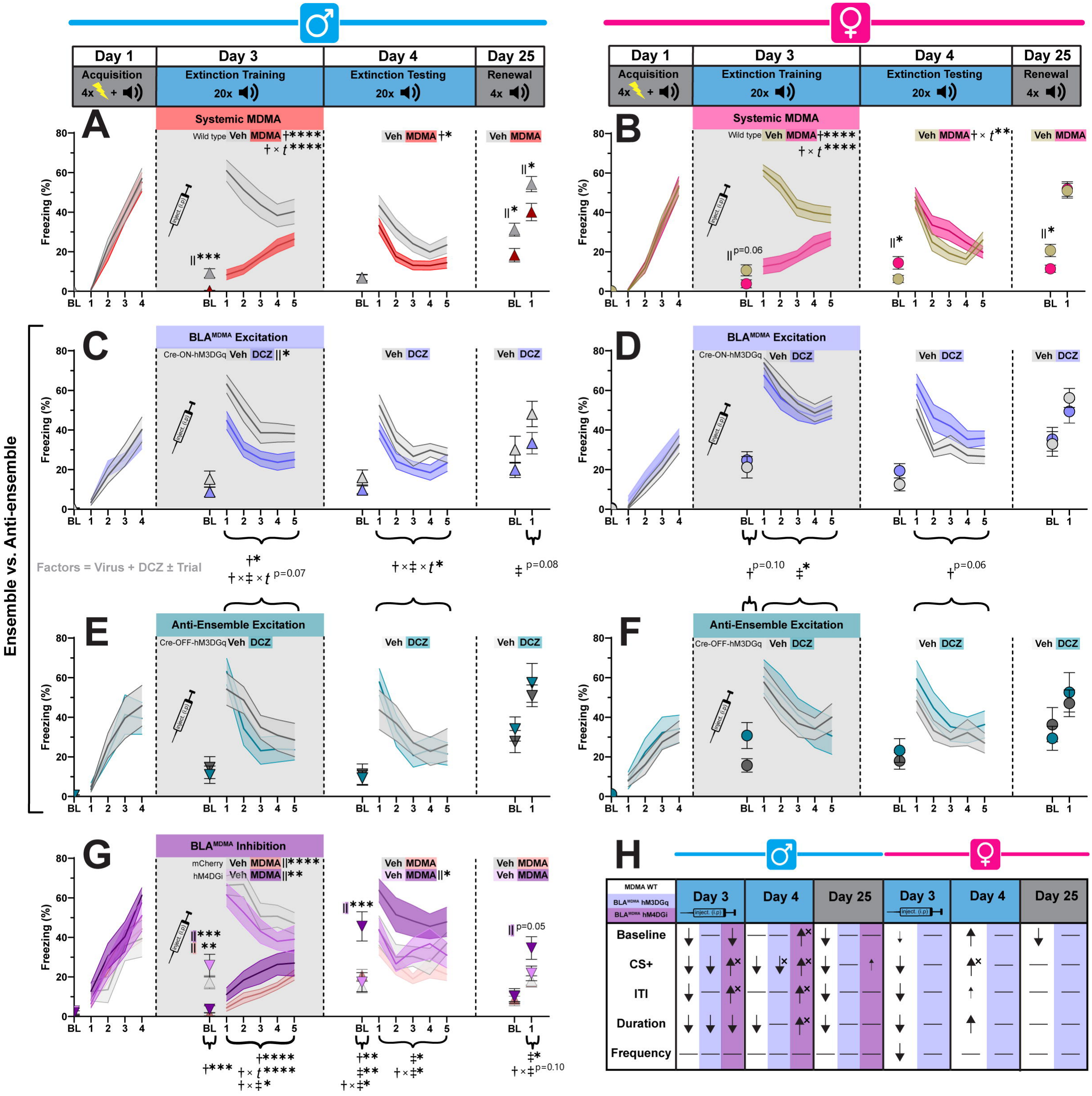
Activation of BLA. ^MDMA^ neurons contribute to MDMA-enhanced fear extinction in male mice. **(A, B)** Schematic of the delay fear conditioning procedure aligned to data showing that systemic MDMA treatment prior to extinction training (t = -30 min) suppressed freezing behavior in **(A)** male (n = 21/group) and **(B)** female (n = 22/group) WT mice. Tested again 24 hours later, males that received MDMA displayed enhanced extinction retention on day 4, whereas females that received MDMA showed fear generalization to the extinction context and impaired extinction learning. Three weeks later, males and females showed decreased contextual freezing to the acquisition context, but only males showed significantly less CS+-responsive freezing. **(C, D)** Chemogenetic activation of BLA^MDMA^ neurons acutely attenuated freezing in **(C)** males (BLA^MDMA^ ensemble n = 17/group, anti-ensemble n = 7–8/group), but not **(D)** females (BLA^MDMA^ ensemble n = 15–17/group, anti-ensemble n = 8–9/group) upon extinction training. (**E, F**) Chemogenetic activation of the anti-ensemble did not elicit significant pairwise effects. However, **(D)** in males, a main effect of DCZ was detected during extinction training along with a trending DCZ × Ensemble × Trial Block effect, which was significant 24 hours later upon extinction testing. No significant effects were detected upon fear renewal other than a trending main effect of virus (i.e., ensemble). **(F)** In females, a trending effect of DCZ at baseline and a significant main effect of virus throughout CS presentations were detected upon extinction training, as well as a trending effect of DCZ 24 hours later. **(G)** Co-administration of DCZ and MDMA during extinction training decreased CS+-responsive freezing in mCherry- and (less so) hM4DGi-expressing male TRAP2 mice (n = 9/group), yielding significant MDMA × Trial Block and MDMA × Virus interactions. Upon extinction testing 24 hours later, hM4DGi-expressing animals previously injected with MDMA displayed increased baseline freezing and impaired extinction retention, as evidenced by a significant MDMA × Virus interaction and pairwise differences in average CS+-responsive freezing. These animals also showed a trend toward more CS responsive freezing upon fear renewal. (**H**) Summary of freezing responses associated with MDMA and chemogenetic manipulations presented in **A**–**G** and **Supplementary Figures 1–3**. Arrows indicate the directional effect of MDMA or chemogenetic manipulations. Large arrows indicate statistically significant effects; small arrows indicate trending effects (i.e., *p* ≤ 0.1); × indicates significant interactions. Freezing data for baseline and individual CS trial blocks are shown in **Fig. 3**; data for average CS freezing, ITI freezing, bout duration, and bout frequency are detailed in **Supplementary Figures 1–3**. Abbreviations: BLA^MDMA^, MDMA-activated BLA neurons; Veh, vehicle; CS, conditioned stimulus; ITI, inter-trial interval; DCZ, deschloroclozapine; BL, baseline. Data are presented as the mean ± SEM from males (left, triangles) and females (right, circles). Sexes were analyzed separately for each manipulation. Statistical significance is indicated by *p < 0.05, **p < 0.01, ***p < 0.001, ****p < 0.0001 for ^II^pairwise comparisons (unpaired t-tests or Bonferroni-corrected *post hoc* tests), ^†^main effect of drug (MDMA or DCZ), ^‡^main effect of virus type, ^*t*^main effect of trial block, ^×^interaction. For simplicity, main effects of trial block are only shown as part of interaction terms, and any effect with p > 0.1 is noted.

Nearly all extant rodent studies on the behavioral effects of MDMA focus on male subjects [34], and none have intentionally explored the impact of MDMA on fear extinction in female mice. We tested WT females in the same ABA extinction procedure described above. As in males, MDMA acutely attenuated both CS-responsive freezing during extinction training (**Fig. 3B**, main effect of MDMA, F_(1,42)_ = 38.75, *p* < 0.0001; MDMA × Trial Block, F_(2.675, 112.3)_ = 22.60, *p* < 0.0001) and contextual freezing upon fear renewal (**Fig. 3B**, *t*_(33.5)_ = 2.558, *p* = .0152). However, females displayed threat generalization to the extinction context when tested 24 hours after MDMA administration as evidenced by enhanced freezing during the 3-min baseline period (**Fig. 3B**, *t*_(33.33)_ = 2.202, *p* = .0347) and impaired extinction learning (**Fig. 3B**, MDMA × Trial Block F_(2.825,118.6)_ = 5.087, *p* = 0.0029). Based on these unexpected potential sex differences, we performed exploratory statistical analyses to understand how the effects of MDMA on fear extinction may differ in male and female mice. These analyses showed significant MDMA × Sex interactions for several behavioral parameters during the fear extinction protocol, including: freezing bout frequency during extinction training (**Fig. S1A**, MDMA × Sex, F_(1,79)_ = 5.269, *p* = 0.0244), as well as freezing bout duration, ITI- and CS-responsive freezing 24 hours later (**Fig. S1B**, MDMA × Sex: F_(1,82)_ = 6.327, *p* = 0.0138, F_(1,82)_ = 4.815, *p* = 0.0310, and F_(1,82)_ = 4.901, *p* = 0.0296, respectively). Only males tended to show decreased bout duration throughout extinction training, testing, and fear renewal (**Fig. S1A, C**, *t*_(79)_ = 4.096, *p* = 0.0001, *t*_(82)_ = 1.449, *p* = 0.1511, and *t*_(82)_ = 2.369, *p* = 0.0202, respectively) without a change in bout frequency.

To assess the contribution of BLA^MDMA^ neurons to fear memory modulation, we subjected TRAP2 mice expressing hM3DGq in either BLA^MDMA^ neurons or the anti-ensemble to delay fear conditioning and analyzed males and females separately. In male animals, we detected a main effect of acute DCZ on CS-responsive freezing (F_(1,45)_ = 4.650, *p* = 0.0364) and a trending DCZ × Ensemble × Trial Block interaction (F_(4,180)_ = 2.229, *p* = 0.0677). DCZ attenuated freezing only upon BLA^MDMA^ excitation (**Fig. 3C, Fig. S2A**; *t*_(45)_ = 2.851, *p* = .0131), which accompanied a reduction in freezing bout duration (**Fig. S2A**; *t*_(45)_ = 3.073, *p* = .0072). Twenty-four hours later, we detected a significant DCZ × Ensemble × Trial Block interaction (F_(2.736, 123.1)_ = 2.909, *p* = 0.0419), suggesting chemogenetic excitation differentially impacted extinction between ensembles, although no significant group differences were detected *post hoc* (**Fig. S2B**). Chemogenetic excitation of BLA^MDMA^ neurons or the anti-ensemble did not significantly alter contextual or CS-responsive freezing upon fear renewal in males (**Fig. 3C, Fig. S2C**), or at any time point in females (**Fig. 3D, Fig. S2**). We then asked whether the BLA^MDMA^ ensemble, which was critical for MDMA-evoked social preference, was also necessary for the effects of MDMA on fear extinction retention and fear renewal. Since only male WT animals showed these effects, we performed surgeries and TRAPing, as in **Fig. 1G**, only in male TRAP2 mice to drive mCherry or hM4DGi expression in BLA^MDMA^ neurons. Chemogenetic inhibition of BLA^MDMA^ neurons attenuated the acute effects of MDMA on CS-responsive freezing (**Fig. 3G, Fig. S3A**; MDMA × Virus and F_(1,32)_ = 4.783, *p* = 0.0362) and ITI freezing (**Fig. S3A**, MDMA × Virus and F_(1,32)_ = 4.290, *p* = 0.0465). Chemogenetic inhibition during extinction training was also associated with threat generalization to the extinction context (**Fig. 3G**, baseline MDMA × Virus F_(1,32)_ = 5.250, *p* = 0.0287; **Fig. S3B**, ITI MDMA × Virus F_(1,32)_ = 7.220, *p* = 0.0113), impaired extinction retention (**Fig. 3G**, MDMA × Virus F_(1,32)_ = 6.454, *p* = 0.0161), and pairwise comparisons indicated a trend toward increased CS-responsive freezing upon fear renewal in MDMA-treated hM4DGi animals (**Fig. 3G, Fig. S3C**; t_(32)_ =□2.328, *p* = 0.0528).

## DISCUSSION

The prosocial and fear extinction effects of MDMA are believed to be critical driving forces in the therapeutic effects of MDMA toward psychiatric disorders like PTSD and have accordingly been the subject of meticulous investigation [7,34,46]. Prior reports have primarily focused on the direct action of MDMA on monoamine systems within specific brain regions, delineating neurochemical factors and receptors involved in the behavioral effects of MDMA [8,10,45,47,48]. However, MDMA, like other promiscuous drugs, has a host of indirect effects on multiple brain systems that may be critical for its therapeutic mechanism [34,35]. Focusing on neural ensembles as the unit of analysis circumvents assumptions about direct molecular actions of MDMA and allows a path to identify brain-wide mechanisms of drug action [49,50]. In the present study, we directly address the role of an MDMA-activated BLA ensemble using viral manipulations and transgenic mice that afford precise capture and control of neural populations activated during the experience of MDMA and compare these effects to manipulation of spatially proximal populations insensitive to MDMA. Using this technique, we identified an MDMA-activated neural ensemble in the BLA that causally contributes to MDMA-elicited social approach in both sexes, and to the effects of MDMA on fear extinction in male mice.

For social behavior, inhibiting the BLA^MDMA^ ensemble abolished MDMA-elicited social preference, while activating it recapitulated the effect of MDMA. Strikingly, this behavioral mimicry showed ensembleness, as activation of the anti-ensemble did not impact social preference. Anti-ensemble activation did, however, enhance exploratory behavior and social withdrawal (effects not observed following BLA^MDMA^ ensemble activation), demonstrating that the BLA^MDMA^ ensemble and anti-ensembles distinctly influence behavior. This behavioral specificity extended to conditioned place preference: excitation of neither ensemble induced place preference, in contrast to the rewarding effects of systemic MDMA [34] and activation of genetically- [17] or projection-defined BLA subpopulations [51,52]. These findings identify BLA^MDMA^ neurons as a crucial substrate for the acute prosocial effect of MDMA in mice, consistent with previous work demonstrating that neural populations in the mouse BLA enhance social behaviors [13,19,53].

Prior work suggests that BLA infusion of MDMA is sufficient, and local serotonin receptor activation required, for MDMA-evoked social approach in mice [10], consistent with our finding that BLA^MDMA^ neurons are necessary and sufficient for MDMA-evoked social approach. Our own and others’ work has similarly demonstrated that MDMA action in the nucleus accumbens (NAc) is necessary and sufficient for a range of social behaviors [8,47,48]. Together with our mapping data showing robust MDMA-evoked activation in both regions, these findings suggest that the BLA and NAc participate in a distributed network supporting social approach. Importantly, inhibitory manipulations restricted to one brain region can have broader network effects [54,55]. Thus, although engaging either node is sufficient to promote social approach, disrupting signaling in one region may compromise the broader network supporting prosocial effects of systemic MDMA. Future work should define this network and how activity flows within it.

We and others have previously demonstrated that mechanisms in the NAc mediate the abuse-related effects of MDMA [34]. In contrast, BLA^MDMA^ ensemble activity appeared responsible for the prosocial and fear extinction effects of MDMA. This convergence suggests these respective behavioral assays of MDMA may capture a single therapeutically relevant mechanism, although nuance is important. We observed BLA^MDMA^ ensemble-related effects on cued fear extinction only in male mice, though this sexual dimorphism clearly mirrored the effects of MDMA in WT animals (**Fig. 3H**). In males, BLA^MDMA^ excitation acutely reduced CS-responsive freezing during extinction training, as did MDMA administration in WT animals. Twenty-four hours later, we found that BLA^MDMA^ ensemble activation enduringly impacted the pattern of freezing distinct from the anti-ensemble, generally consistent with MDMA effects in WT males. Unsurprisingly, BLA^MDMA^ activation was not as robust an effect as systemic MDMA, yet even 25 days after a single ensemble activation, reduced fear expression was directionally consistent with the effect of systemic MDMA in WT mice. Conversely, and consistent with BLA^MDMA^ ensemble activation findings, chemogenetic inhibition of BLA^MDMA^ neurons during a single systemic MDMA administration reduced defensive freezing, impaired fear extinction at 24 hours and enhanced fear renewal at 25 days relative to systemic MDMA effects.

To our knowledge, these data are the first to specifically examine the effects of MDMA on fear extinction in female mice. Prior reports have found that MDMA modulates threat responses, including extinction, in males [9,45,56–58], which we now observe to be sex-specific. The biological basis of sexually dimorphic threat responses following MDMA administration is presently unknown. Our fear extinction experiments in WT mice comprised acceptable sample sizes aggregated across two separate cohorts where we assume that dominance hierarchies and estrous phases were randomized across treatments, suggesting the sex-dependent effects of MDMA are not likely to represent a false positive. Prior work indicates that sex hormones can exert opposite-sex effects on memory consolidation after a drug administration [59], although we did not track sex hormones or their response to MDMA in this study. While sexually dimorphic threat responses have been observed following fear conditioning in rats [60], similar responses have not been observed in mice [61], may be protocol-dependent [62], and may be absent until a mechanistically specific pharmacological challenge [59]. Since associative learning is best represented by freezing in male and female mice [61], we performed detailed *post hoc* analyses of freezing patterns to better understand the observed sex difference. In males, MDMA acutely and enduringly attenuated the duration of CS-responsive freezing bouts, but not bout frequency, suggesting a preserved ability to perceive threatening stimuli but an attenuated maintenance of a cue-induced defensive state. While females also showed an acute reduction in freezing, it accompanied a decrease in bout frequency, suggesting that MDMA decreased the ability to perceive the ongoing CS, which we speculate may have contributed to subsequent fear generalization and impaired extinction learning.

How the observed sex-specificity in fear extinction translates to human MDMA-related biology is presently unclear. Clinical trials rarely disaggregate efficacy by sex as in preclinical studies, and psychedelic trials, including MDMA Phase III trials for PTSD, are typically underpowered to detect sex × treatment interactions [2]. However, healthy participant trials suggest that MDMA may have sexually dimorphic effects on emotional cognition, and females may experience more intense physiological and subjective negative effects of MDMA [63–65]. The observed sex differences may predict clinically relevant effects in humans, such as sex-specific coping strategies, or provide a behavioral fingerprint for drug discovery programs seeking to mimic the behavioral effects of MDMA. Further investigation of both possibilities could inform cross-species translation and therapeutic development for both sexes.

Several limitations warrant consideration when interpreting our findings. First, although the BLA shows only modest cFos expression in the home cage [66], TRAPing in a social context with familiar cage mates during MDMA exposure may have contributed to the recruitment of the BLA^MDMA^ ensemble. Second, evidence for the enduring effects of ensemble excitation on fear extinction in males was limited. Although we detected a DCZ × Ensemble × Trial Block interaction during extinction retention, follow-up comparisons did not identify significant group differences. Chemogenetic excitation upon fear extinction was performed using the same animals exposed to social preference testing, and ensemble cohorts were not powered for sex-stratified analyses of fear extinction. Third, chemogenetic excitation may not precisely mimic MDMA-evoked neural firing patterns necessary for neural and behavioral plasticity [67]. Fourth, our bilateral viral injections were targeted to cell bodies, leading to indiscriminate activation of multiple BLA^MDMA^ projections, an important caveat given evidence that projections emanating from the same BLA cell-type or separate hemispheres can elicit different behavioral effects [18,68]. Future studies can address these questions by identifying the cell-type represented by BLA^MDMA^ neurons and selectively manipulating projection-defined populations. Finally, we have interpreted our finding that MDMA-evoked GCaMP8m fluorescence represented ensemble-specific cellular activation. Because MDMA, like other serotonergic drugs, is vasoactive [69,70], we cannot exclude the possibility that our photometry finding reflected hemodynamic changes rather than ensemble specificity.

In conclusion, the data reported herein describe the identification of a neural ensemble in the BLA that meaningfully contributes to two of the primary behavioral processes thought to underlie the therapeutic efficacy of MDMA: social approach and fear extinction. Ongoing work in our lab is dedicated to identifying the specific cell-type(s) and circuitry responsible for the behavioral effects of this ensemble. The identification of BLA^MDMA^ neurons may aid in the development of agents that harness the therapeutic utility of MDMA without posing significant abuse potential.

## Data Availability

UNRAVEL software and detailed protocols are available at https://github.com/b-heifets/UNRAVEL. The 30 µm CCFv3 atlas and associated iDISCO+/LSFM template are available through the UNRAVEL installation guide (https://b-heifets.github.io/UNRAVEL/installation.html). Raw data will be made available upon reasonable request.

## Acknowledgments

The authors would like to thank Manuel A. Tiznado of the Stanford Veterinary Service Center (RRID:SCR_023388) for his incredible attention to detail while caring for the animals used throughout this research. We would also like to thank Noriah D. Johnson for conversations that helped shape the authors’ hypotheses, Dr. Michael Florea of Olden Labs for his generosity in providing DOME™ smart lids and associated data analysis packages, the Stanford Cell Sciences Imaging Facility: Neuroscience Microscopy Service (RRID:SCR_023257) for their advice on light-sheet microscopy and providing a Zeiss LSM980 inverted confocal with Airyscan2 for representative images, and the Stanford Gene Vector and Virus Core (RRID:SCR_023250) for custom viral vector design and production.

## Declaration of generative AI and AI-assisted technologies in the manuscript preparation process

### Use of AI tools

During the preparation of this work, the authors used Claude (Opus 5.5), ChatGPT, and Grammarly to assist with manuscript editing and code development for light sheet fluorescence microscopy, fiber photometry, defensive freezing pattern analysis, and Supplemental Table 1. The authors reviewed and revised the resulting content and code as needed and take full responsibility for the published article.

## Author Contributions

**ABC**: Writing - original draft, Writing - Review & Editing, Conceptualization, Funding acquisition, Investigation, Data Curation, Formal analysis, Methodology, Software, Validation, Visualization.

**HS:** Writing – Review & Editing, Investigation, Methodology, Formal analysis, Validation.

**DRR**: Writing - Review & Editing, Data Curation, Formal analysis, Methodology, Software, Validation, Visualization.

**JB**: Writing - Review & Editing, Formal analysis, Methodology, Software, Validation.

**WJZ:** Writing - Review & Editing, Investigation

**NRW**: Writing - Review & Editing, Conceptualization, Methodology, Resources

**MS:** Writing - Review & Editing, Supervision.

**RCM**: Writing - Review & Editing, Supervision.

**BDH**: Writing - Review & Editing, Conceptualization, Methodology, Funding acquisition, Project administration, Resources, Supervision.

