## Supplemental Information for "MDMA activates an amygdala ensemble that enhances social approach and fear extinction but not reward"

^#^Corresponding Author Email: [bheifets@stanford.edu](mailto:bheifets@stanford.edu)

**Table of Contents**

| **Materials:** Chemicals | S3 |
| --- | --- |
| **Materials:** Viruses | S3 |
| **Methods:** Drug preparation and administration | S3 |
| **Methods:** Animals | S3 |
| **Methods:** Stereotactic surgery and TRAPing | S4 |
| **Methods:** Three chamber social preference test | S4 |
| **Methods:** Conditioned place preference | S4 |
| **Methods:** Home cage monitoring | S5 |
| **Methods:** Delay fear conditioning | S5 |
| **Methods:** Fiber photometry | S6 |
| **Methods:** Immunolabeling of tissue sections | S6 |
| **Methods:** Whole brain activity mapping | S7 |
| **Methods:** Whole-brain c-Fos image processing and voxel-wise analysis | S7 |
| **Methods:** Cluster and BLA c-Fos-IF summaries | S8 |
| **Methods:** Visualization | S9 |
| **Methods:** Statistical analysis of behavioral and photometry data | S9 |
| **Figure S1:** Exploratory analysis of sex differences in fear extinction following MDMA administration to WT mice (related to Figure 3) | S10 |
| **Figure S2:** Detailed analysis of freezing behavior following chemogenetic excitation of the BLA^MDMA^ ensemble or anti-ensemble (related to Figure 3) | S11 |
| **Figure S3:** Detailed analysis of freezing behavior following chemogenetic inhibition of the BLA^MDMA^ ensemble (related to Figure 3) | S12 |
| **Supplemental Table 1** | S13 |
| **Supplemental Table 2** | S27 |
| **References** | S97 |

**Chemicals**

Racemic MDMA HCl was synthesized by Organix Inc. (Woburn, MA) and acquired through the National Institute on Drug Abuse drug supply program. Buprenorphine base in polymer (Wedgewood; San Jose, CA) and cocaine (Sigma-Aldrich; St. Louis, MO) were acquired through the Stanford University Environmental Health and Safety office. Deschloroclozapine free base (DCZ) was purchased from Tocris Biosciences (Bristol, UK). Sunflower seed oil, castor oil, and 4-hydroxytamoxifen (4-OHT; ≥70% Z isomer, catalog # H6278) were purchased from MilliporeSigma (St. Louis, MO).

**Viruses**

Viruses were diluted in 1x PBS, with final titers used in this study as follows: AAV8-hSyn-DIO-mCherry (Addgene, Cat # 50459, 2.0 x 10^12^ vg/mL), AAV8-hSyn-DIO-hM4D(Gi)-mCherry (Addgene, Cat # 44362, 2.2 x 10^12^ vg/mL), AAV8-hSyn-DIO-hM3D(Gq)-mCherry (Addgene, Cat # 44361, 1.8 x 10^12^ vg/mL), AAV8-hSyn-FLEX-OFF-hM3D(Gq)-mCherry (Stanford Gene Vector and Virus Core (GVVC); RRID:SCR_023250, Stanford, CA), 1.9 x 10^12^ vg/mL), AAV-DJ-hSyn-FLEX-jGCaMP8m-WPRE (GVVC, Cat # GVVC-AAV-234, 4.1 x 10^12^ vg/mL), AAV-DJ-hSyn-FLEX-OFF-sRGECO-WPRE (GVVC, 4.1 x 10^12^ vg/mL). Both Addgene and GVVC report that vectors were titered using a digital quantitative PCR-based assay. Stanford GVVC titers were determined via multiplexed digital PCR (QIAcuity One, QIAGEN, Hilden, Germany) with primer/probe sets targeting both the WPRE and ITR regions of the recombinant AAV genome. Addgene reports ITR titers, so ITR titer values from GVVC were used for consistency.

**Drug preparation and administration**

Compounds were prepared in saline (MDMA, cocaine), 2% DMSO (v/v, final in saline for deschloroclozapine; DCZ), or 80:20 sunflower seed oil and castor oil (4-hydroxytamoxifen, 4-OHT) and injected i.p. at 0.1 ml/10 g body weight, or, in the case of 4-OHT, at 0.05 ml/10 g body weight. A stock solution of DCZ at 1 mg/mL in DMSO was diluted in saline to give a final concentration of 0.001–0.01 mg/mL. For TRAPing, 4-OHT was dissolved in absolute ethanol at 1 mg/50 µL by vortexing; once dissolved, 80 µL sunflower seed oil and 20 µL castor oil per mg 4-OHT were added, vortexed until transparent, and centrifuged at 5000 x g (37 °C) to remove ethanol, yielding an injection-ready solution of 10 mg/mL 4-OHT.

**Animals**

Adult C57BL/6J (WT) mice were procured from The Jackson Laboratory (Bar Harbor, ME, USA) and crossed with TRAP2^+/+^ mice to produce TRAP2^+/-^ offspring. Experimental animals were maintained in an SPF facility (20–23 °C, 30–70% humidity) with a 12 h light:dark cycle. Animals were housed 2–5 per cage in ventilated Innovive (San Diego, CA) cages containing ALPHA-dri^®^ (Shepherd Specialty Papers, Watertown, TN, USA), Enviro-dri® (Fibercore, Cleveland, OH, USA), and a paper tube (Pacific Paper Tube Inc., Stockton, CA, USA) with *ad libitum* access to chlorinated water (Innovive, Cat # M-WB-300C) and irradiated rodent chow (Envigo Teklad; Madison, WI, USA; Cat # 2918). Pregnant dams and newly weaned pups (p22–25) were given ~15 g of DietGel^®^ Boost (ClearH2O; Westbrook, ME, USA).

Wild-type and hM4DGi-expressing TRAP2 animals were used only once to minimize the impact of multiple MDMA administrations on subsequent behavioral tests. In contrast, hM3DGq-expressing animals were subjected to multiple behavioral tests, interspaced by at least 1 week, in the following order: social preference, delay fear conditioning, conditioned place preference, home cage monitoring.

**Stereotactic surgery and TRAPing**

Surgery was performed on 252 TRAP2^+/-^ mice at a median age of 8 weeks (IQR 6–10 weeks; range 5–19 weeks). Animals were anesthetized with 5% isoflurane and maintained at 2% isoflurane, 0.5 L/min oxygen. Prior to the incision, animals were injected with saline (i.p.), 0.1 mg/kg buprenorphine ER (s.c.), and lidocaine (1 mg, local). Viruses were loaded into a syringe (Hamilton Company, Reno, NV, USA) fitted with a 33-gauge blunt needle. Fiber optic cannulae were affixed to the skull using C&B Metabond® (Parkell, Inc., Edgewood, NY, USA). Animals recovered from surgery in a fresh cage and were provided ~15 g of DietGel® Boost. TRAPing occurred during the light cycle (12:00–14:00) and at a median age of 10 weeks (IQR 8–12 weeks; range 6–21 weeks).

**Three-chamber social preference test**

The three-chamber apparatus (length × width × height; 66 cm × 23 cm × 40.5 cm, black walls and a white floor) consisted of two outer chambers (26 cm × 23 cm) connected by a center chamber (13 cm × 23 cm). A 1 cm thick black board with 6.5 cm diameter holes drilled 2 cm from the floor for mouse passage was used to create the two outer chambers and the center chamber. Two empty wire frustum-shaped cages (8.5 cm in top diameter, 10 cm in bottom diameter and 10 cm high) were placed in two separate compartments. To prevent the mice from climbing onto the wire cages, cylindrical plastic objects (8.5 cm in diameter and 4 cm high), covered with black tape, were placed on top of each cage. Additionally, a 500 g weight (4 cm in diameter and 5.5 cm high) was added to ensure the wire cages remained stationary. Video was acquired by a computer-controlled ceiling-mounted digital camera.

Prior to testing, a mouse was placed in the center chamber and allowed to explore the two empty wire cages for 15 minutes (habituation session), which was terminated by isolating the mouse in the center chamber for ~2 min. During this time, a novel mouse of the same age and sex (C57BL/6J, The Jackson Laboratory) was placed in one wire cage and a novel object (toy frog with a similar volume to a mouse) in the other wire cage. The mouse was then allowed to freely explore the three chambers for 35 minutes (test session). The time the test mouse spent in each chamber was measured by video tracking software EthoVision XT 17 (Noldus Information Technology, Wageningen, The Netherlands; RRID:SCR_000441). The sociability index was calculated as [(Novel mouse time − Novel object time) / (Novel mouse time + Novel object time)] x 100. Mice were excluded if they either exhibited a strong preference for either chamber during the habituation session (sociability index above 80 or below -80) or remained in the center chamber continuously; exclusions were applied per session. In the hM3DGq ensemble experiment (**Figure 2B**), a subset of mice was retested after at least 7 days with the opposite treatment (vehicle or DCZ) in a counterbalanced crossover design, which increased statistical power by providing within-animal comparisons. Before the habituation session, DCZ (0.01 mg/kg for chemogenetic inhibition, 0.1 mg/kg for chemogenetic excitation) was administered intraperitoneally, followed immediately by the administration of (±)-MDMA (7.5 mg/kg). The wire cages and the three-chamber apparatus were cleaned with 70% ethanol between experimental sessions.

**Conditioned place preference**

Place preference pairings and tests occurred in custom-built acrylic boxes (length × width × height: 28 cm × 28 cm × 22 cm). Contexts were differentiated by the presence of black circles or horizontal stripes on surrounding walls, separated by an acrylic divider. During test sessions, the divider was transparent with a 6 cm diameter hole centered and located 2 cm above the floor, whereas an impermeable divider mimicking the context of the surrounding 3 walls was used for pairing sessions. Prior to pairings, animals were placed in the center of the box and allowed to freely roam for 30 minutes (pre-test). Animals were then assigned to contexts for vehicle and drug pairings according to a balanced design wherein the mean preference upon pre-test for the drug-paired context approximated 50%. Over the subsequent 4 days, animals were administered vehicle or drug (0.1 mg/kg DCZ or 15 mg/kg cocaine, i.p.) and placed into the pre-assigned context for 30 minutes; one pairing was performed each day, and the treatment condition was alternated between successive days. Twenty-four hours after the final pairing, animals were placed again into the center of the box and allowed to freely explore both contexts for 30 min (post-test). Video was acquired by a ceiling-mounted digital camera and analyzed offline with Viewer3 (Biobserve, Germany) to quantify time spent in the drug-associated chamber before and after pairings.

**Home cage monitoring**

To quantify exploratory behavior in the home cage, animals were ear-tagged with numerically labeled aluminum plates to ensure accurate Computer Vision-aided individual animal identification (4–5 per cage). After weighing and ear-tagging, cage mates were transferred to a fresh Innovive cage retrofitted with a food hopper and red transparent enrichment tube to allow continuous obstruction-free animal identification with in-rack DOME^TM^ smart lids (Olden Labs; San Francisco, CA, USA). Animals were habituated to the new cage undisturbed for at least 2 days, followed by injection habituation with saline (once daily for 3 days). Twenty-four hours after the last saline injection, animals were injected with vehicle (2% DMSO in saline), and twenty-four hours after that, injected with 0.1 mg/kg DCZ. Injections occurred between 11:30 am and 2:30 pm at the vivarium cage-change station and were minimally disruptive (~5 min per cage) with no room entries in the hour before and after injection. Continuous animal tracking data were acquired automatically using proprietary software (MOT version 2.3, Olden Labs). We focused our analysis on the timepoint spanning 20–80 min after injection, as this most closely represented the time course of our other behavioral tests and minimized noise associated with injection-related activity bursts.

**Delay fear conditioning**

To assess the impact of MDMA on fear extinction retention, we performed a delay fear conditioning procedure. On day 1 of the experiment (acquisition session), mice were placed in context A, which was defined by peppermint scent, metal walls, and foot-shock bars, and cleaned with 10% Simple Green between sessions. The session consisted of a 180 sec baseline session followed by 4x presentations of the conditioned stimulus (CS; 30 sec, 4.5 kHz, 80–85 dB tone) which co-terminated with an unconditioned stimulus (US; 1 sec, 0.7 mA foot shock). Each CS-US pairing was separated by a pseudo-random intertrial interval (ITI; 50–110 sec). For each experiment, groups of mice were assigned to a treatment condition based on a balanced rate and magnitude of their freezing response.

Two days later (day 3), mice were injected with the assigned treatment regimen and isolated in fresh, empty cages for 30 min (WT and hM4DGi experiments) or 5 min (hM3DGq experiments). After this time, mice were placed into context B, located in a separate room from context A and consisting of similarly sized independent chambers with vanilla scent, blue colored plastic walls and floor, and cleaned with 70% ethanol between trials. Extinction training sessions entailed a 180 sec baseline followed by 20x CS presentations with 20–50 sec ITI. Twenty-four hours later (Day 4), mice were isolated again for 30 min in fresh, empty cages, then placed into context B for an extinction procedure identical to the prior day. Three weeks later (Day 25), fear renewal was tested by placing mice back into context A for a session consisting of a 180 sec baseline followed by 4x CS presentations separated by 50–110 sec ITI.

Mice were removed from the testing chambers 30 sec after termination of the final tone. Following the sessions on days 1, 3, and 4, mice were isolated in fresh cages for at least one hour before being returned to their home cage to minimize exposure to untested cage mates. Freezing was quantified by a skilled observer blinded to treatment conditions using FreezeFrame5 (Actimetrics, Wilmette, IL, USA; RRID:SCR_014429) and a 1-sec bout threshold. The duration and frequency of freezing bouts were extracted from CS-associated epochs.

**Fiber photometry**

Recordings were performed in a fresh open-top Innovive cage with ALPHA-Dri^®^ bedding directly adjacent to the photometry rig (RZ5P running Synapse software; Tucker-Davis Technologies, Alachua, FL, USA). Low autofluorescence fiber optic patch cords (400 µm core, NA=0.57, Doris Lenses Inc., Cat # D207-1429) were used to deliver LED excitation light (400-410 nm at 30 µW, 450-490 nm at 85 µW, and 555-570 nm at 34 µW) via the minicube (Doric Lenses Inc, Québec, QC, Canada) to a surgically implanted fiber optic cannula terminating in the BLA. Drug effect recordings consisted of a 30 min baseline followed by injection with saline or 7.5 mg/kg (±)-MDMA and at least 90 min of additional collection at a 1000 Hz sampling rate. Each mouse was recorded on separate days after treatment (≥7 days apart; MDMA first in 11/16 mice and saline first in 5/16 mice). Raw data were detrended separately for each channel by fitting a discontinuous segment (20 min before injection and final 20 minutes of recording) to a biexponential decay function. Fluorescence signals were processed by subtracting the 405 nm isosbestic signal from calcium-dependent 465 nm (GCaMP8m) and 560 nm (sRGECO) signals to correct for motion artifacts, downsampled by a factor of 10, and smoothed with a 2 sec moving average window. Data were aligned to the injection timepoint and z-score normalized to the mean and standard deviation of the pre-injection baseline signal. Integrated area under the curve was then analyzed in 15-min bins from 0–90 min post-injection. Binned AUC was analyzed by three-way repeated measures ANOVA with treatment, ensemble, and time as within-subject factors, with Greenhouse-Geisser correction applied to all terms containing time and Bonferroni-corrected paired comparisons across the six bins within each channel; preprocessing and analysis used Python 3.11.9 (NumPy 2.4.2, SciPy 1.17.0, pandas 3.0.0).

**Immunolabeling of tissue sections**

Fixed brains (10 mL 4% PFA in 1x PBS, 4 °C overnight) were washed 2x in 10 mL of 1x PBS and sectioned at 50–100 µm with a vibratome (VT1200S, Leica Biosystems, Nussloch, Germany). Tissue sections were washed 3x 1 mL 1x PBS (pH = 7.4, rt). Sections were then incubated at 4 °C overnight in 5% hydrogen peroxide in 1x PBS to attenuate autofluorescence. The next day, sections were washed twice with 1 mL 1x PBS, and incubated for 1 hr in 1 mL permeabilization solution (1x PBS, 0.1 M glycine, 10% DMSO, 0.2% Triton-X 100, pH = 7.4, rt), 1 hr in 1 mL blocking solution (1x PBS, 5% DMSO, 5% goat serum, 1% bovine serum albumin, 1% Triton-X 100, 5 U/mL heparin, pH = 7.4, rt), and overnight with primary antibody in carrier solution (1x PBS, 2.5% goat serum, 0.2% tween-20, 0.1% bovine serum albumin, 5 U/mL heparin, 0.02% sodium azide, pH = 7.4, rt). Sections were then washed 4x 5 min with 2 mL PtWH (1x PBS, 0.2% Tween-20, 5 U/mL heparin, pH = 7.4, rt) and incubated for 2 hours with secondary antibody in carrier solution. Sections were then washed 4x 5 min with 2 mL PtWH, 2x 5 min with 1x PBS, and dipped in Milli-Q water prior to being mounted on slides. Primary antibodies used in this study and their concentrations are as follows: chicken anti-GFP (Aves Labs, Davis, CA, USA, Cat # GFP-1020, RRID:AB_10000240, 1:2000) and guinea pig anti-RFP (Synaptic Systems GmbH, Göttingen, Germany, Cat # 390004, RRID:AB_2737052, 1:1000). Secondary antibodies (Invitrogen, Carlsbad, CA, USA) used in this study and their dilutions are as follows: goat anti-chicken IgY Alexa Fluor 488 (Cat # A11039, RRID:AB_2534096, 1:500) and goat anti-guinea pig IgG Alexa Fluor 568 (Cat # A11075, RRID:AB_2534119, 1:500).

**Whole brain activity mapping**

Wild-type animals were habituated to a new room for at least one hour two days leading up to experience capture. On the day of the injection, animals were habituated to the room for one hour, injected with saline or MDMA, and left undisturbed in their home cage for two hours. Mice were then deeply anesthetized with isoflurane or pentobarbital (100 mg/kg, i.p.) and transcardially perfused with 10 mL 1x PBS and 10 U/mL heparin followed by 10 mL 4% paraformaldehyde (PFA) in 1x PBS. Brains were quickly extracted and fixed in 4% PFA overnight at 4°C before storage in 1x PBS and 0.02% sodium azide at 4 °C. Whole-brain immunofluorescent labeling, iDISCO+ tissue clearing, imaging, and analysis were performed as previously described for hemispheres, except that incubations used twice the volume [1]. Due to product discontinuation, brains from male and female mice were immunolabeled with different rabbit anti-cFos primaries at 1:500 dilution: Synaptic Systems pAb Cat # 226 003, RRID:AB_2231974: (males) or mAb Cat #: 226 008, RRID:AB_2891278 (females). Notably, we observed an increase in non-specific labeling of cortical tissue with the rabbit anti-cFos mAb (Cat # 226 008, RRID:AB_2891278), and the female anterior cortex was occluded during image acquisition due to improper agarose embedding requiring a sample holder that contacted the tissue.

**Whole-brain c-Fos image processing and voxel-wise analysis**

Whole-brain light-sheet fluorescence microscopy images were processed and analyzed using a refactored version of UNRAVEL [1]. Analyses used UNRAVEL v1.0.0-beta.13, available at <https://github.com/b-heifets/UNRAVEL/releases/tag/v1.0.0-beta.13>, with documentation at <https://b-heifets.github.io/UNRAVEL/>. Male and female c-Fos mapping experiments were processed as separate datasets. For atlas registration, autofluorescence images were resampled to 50 µm isotropic resolution, and brain masks were generated using Ilastik. Masked autofluorescence volumes were then manually edited in 3D Slicer (v4.13) to remove residual non-zero voxels outside the brain and correct regions of incomplete masking. The masked autofluorescence images were registered to a custom iDISCO+/light-sheet microscopy template aligned to the Allen Mouse Brain Common Coordinate Framework version 3 (CCFv3, 2020) at 30 µm isotropic resolution. The 30 µm CCFv3 atlas and associated iDISCO+/LSFM template are publicly available through the UNRAVEL installation guide (https://b-heifets.github.io/UNRAVEL/installation.html). Registration quality was visually assessed in FSLeyes by warping the atlas into each sample’s autofluorescence space and overlaying the atlas wireframe on the masked autofluorescence image. Bias-field correction was applied when needed to improve intensity homogeneity and registration quality. The resulting transformations were then applied to the c-Fos images to map them into CCFv3 atlas space.

For voxel-wise analysis, c-Fos immunofluorescence images were background-subtracted using a rolling-ball radius of 4 pixels and transformed to the 30 µm CCFv3 atlas space. An analysis mask excluded the CCFv3 root/undefined space, ventricles, fiber tracts, and olfactory bulb. In brains containing localized missing or occluded tissue, missing atlas-space signal was repaired using missing-tissue masks and corresponding mirrored contralateral tissue volumes. Each atlas-space, background-subtracted c-Fos-IF image was then independently z-score normalized within the analysis mask. Following normalization, left- and right-hemisphere signals were pooled within each animal by reflecting one hemisphere across the midline and averaging corresponding voxels. The resulting hemisphere-averaged images were spatially smoothed using a Gaussian kernel with σ = 90 µm. The final male analysis included 10 saline- and 10 MDMA-treated brains. The final female atlas-space dataset contained 10 saline- and 8 MDMA-treated brains.

Male and female datasets were analyzed independently using voxel-wise, unpaired two-group permutation tests implemented with FSL’s randomise tool [2]. Analyses used 30,000 permutations and the hemisphere analysis mask described above. Directional contrasts tested MDMA > saline and saline > MDMA. To identify candidate ensembles for activity-dependent TRAPing, we focused on regions showing greater c-Fos-IF in MDMA-treated than in saline-treated mice. Permutation-derived voxel-wise p-values were corrected for multiple comparisons using the false discovery rate (FDR) method, with q < 0.05 used for the male and female maps presented in **Figure 1**. For male and female mice, the p-value cutoff corresponding to FDR correction at q < 0.05 was 0.0026 in the uncorrected voxel-wise p-value maps. Contiguous suprathreshold voxels were labeled as clusters for anatomical localization, visualization, and quantification. A minimum cluster extent of 100 contiguous voxels was applied.

**Cluster and BLA c-Fos-IF summaries**

The anatomical distribution of FDR-corrected voxels was determined based on overlap with CCFv3 regions. Because voxel-wise inference was performed after averaging corresponding left- and right-hemisphere voxels, hemisphere-averaged cluster maps were mirrored across the midline for bilateral visualization. For the BLA summaries in **Figure 1E**, an anatomical BLA mask was generated from CCFv3 region IDs 293, 301, and 441. The mask was intersected with the MDMA > saline FDR cluster map, and the mean z-scored c-Fos-IF within the resulting BLA-overlapping cluster voxels was calculated separately for each animal using the smoothed images. These measurements were used to summarize the magnitude and direction of the voxel-wise-defined BLA effect and were not used to determine voxel-wise statistical significance or cluster boundaries.

Anatomical and intensity-based summaries of all FDR-significant clusters from the MDMA > saline voxel-wise analyses are provided in **Supplementary Table 2** separately for male and female mice. For each cluster, the table reports cluster ID, volume (mm³), center of gravity (CoG) in 30 µm CCFv3 atlas-space coordinates, approximate anatomical assignment, and the four CCFv3 regions contributing the largest proportions of cluster volume. Mean z-scored c-Fos-IF was extracted from the smoothed images for each cluster and animal, and saline- and MDMA-treated mice were compared using unpaired *t*-tests. Sample-level values are provided together with group means, effect differences, and statistical significance. A region abbreviation key is also provided for interpretation of CCFv3 anatomical labels.

**Visualization**

Voxel-wise statistical analyses were performed in 30 µm CCFv3 atlas space. For figure preparation, the corresponding 30 µm cluster maps, voxel-wise *p*-value maps, and averaged autofluorescence images were resampled to the 10 µm CCFv3 reference grid. Nearest-neighbor interpolation (zoom order 0) was used for discrete cluster maps, whereas linear interpolation (zoom order 1) was used for continuous p-value maps and averaged autofluorescence. CCFv3 annotation volumes used for orthogonal slice visualization were generated at 200 × 10 × 10 µm or 10 × 10 × 200 µm for coronal and sagittal views, respectively.

**Statistical analysis of behavioral and photometry data**

Social preference in wild-type mice and in the mCherry-controlled chemogenetic experiments was analyzed by two-way ANOVA with drug treatment and sex (WT) or drug treatment and virus (DREADDs) as factors, and post hoc pairwise comparisons were corrected using the Bonferroni method. Because a subset of mice in the hM3DGq ensemble experiment (**Figure 2B**) was tested under both vehicle and DCZ, these data were analyzed in R 4.3.3 (lme4 1.1.35.1, lmerTest 3.1.3, emmeans 1.10.0) using a linear mixed-effects model with virus (i.e., ensemble), DCZ treatment, and their interaction as fixed effects and animal as a random intercept, which uses both within-animal and between-animal information and retains all animals. Significance of fixed effects was assessed using Kenward-Roger approximated degrees of freedom, and post hoc comparisons of DCZ versus vehicle within each ensemble were Bonferroni-corrected across the two comparisons. Home cage monitoring data were analyzed using a repeated measures two-way ANOVA design. Conditioned place preference data were analyzed for each group independently using a paired t-test to compare mean preference for the drug-paired chamber before and after training. Fear acquisition data were analyzed using a two-way ANOVA to assist in assigning subject treatments such that means and SDs were comparable to avoid chance differences due to acquisition. Due to the temporal, contextual, and learning parameters at play within and across test sessions, and our unintentional identification of a sex difference, freezing associated with the baseline, CS, and ITI within each sex were analyzed separately for each day. Accordingly, data from WT animals were analyzed separately for males and females using unpaired t-tests or two-way repeated measures ANOVA as appropriate. Statistical comparisons between WT males and females were performed using a two-way or repeated measures three-way ANOVA as appropriate to explore interactions between MDMA treatment and trial block with post hoc comparisons using uncorrected Fisher’s LSD test to explore unplanned sex differences. To analyze data from delay fear conditioning associated with chemogenetic manipulations, we used two-way ANOVA tests with drug treatment and virus as factors; post hoc pairwise comparisons were corrected using the Bonferroni method. We used three-way repeated measures ANOVA tests to determine if there was an interaction between the primary factors of drug and viral manipulation with trial blocks during extinction. For data in **Figure 3A**, a technical error precluded data collection for three MDMA-treated male WT animals upon extinction training, leading to a reduced group size on day 3.

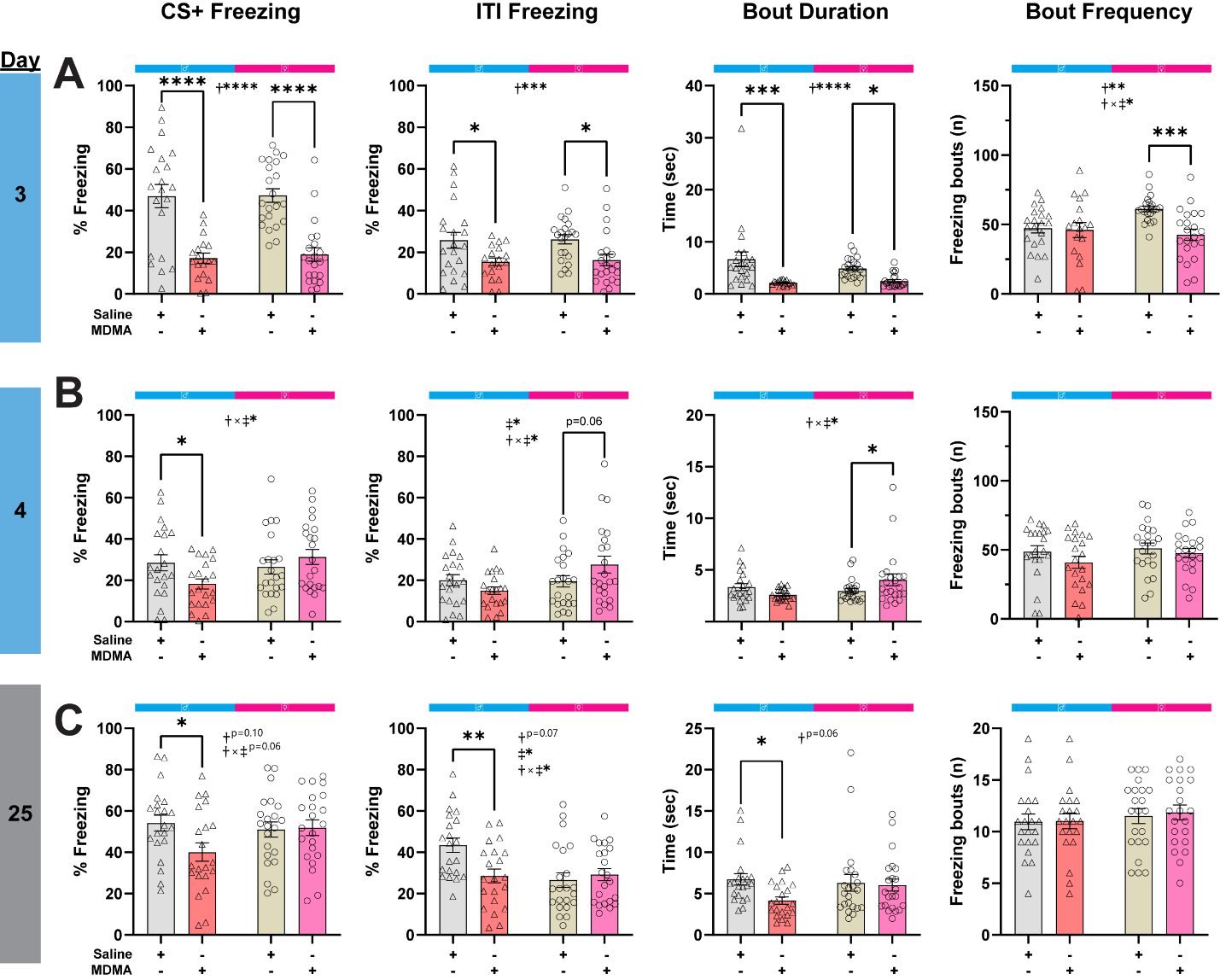
**Supplemental figure 1.** Exploratory analysis of averaged freezing behavior in male and female WT mice following saline or MDMA treatment during 20 CS extinction training. (**A**) Acute MDMA similarly suppressed CS and ITI-relevant freezing, as well as freezing bout duration in males (n = 21/group) and females (n = 22/group), but sex-dependently decreased the frequency of freezing bouts in females. (**B**) Extinction testing 24 hours after injection revealed that MDMA treatment sex-dependently decreased CS-responsive freezing in males, while increasing ITI freezing and bout duration in females. (**C**) Upon fear renewal testing in the acquisition context, MDMA treatment sex-dependently decreased CS- and ITI-responsive freezing, and post hoc tests indicated that freezing bout duration was only decreased in male animals that received MDMA. Abbreviations: CS, conditioned stimulus; ITI, intertrial interval. Data are derived from those presented in **Figure 3A-B** and presented as the mean ± SEM from males (triangles) and females (circles). To facilitate exploration of sex differences, data were analyzed by two-way ANOVA and post-hoc comparisons were performed using Fisher’s LSD test. Statistical significance is indicated by *p < 0.05, **p < 0.01, ***p < 0.001, ****p < 0.0001 for pairwise comparisons (bracketed), ^†^main effect of MDMA, ^‡^main effect of sex, ^×^interaction; any effect with p > 0.1 is noted.

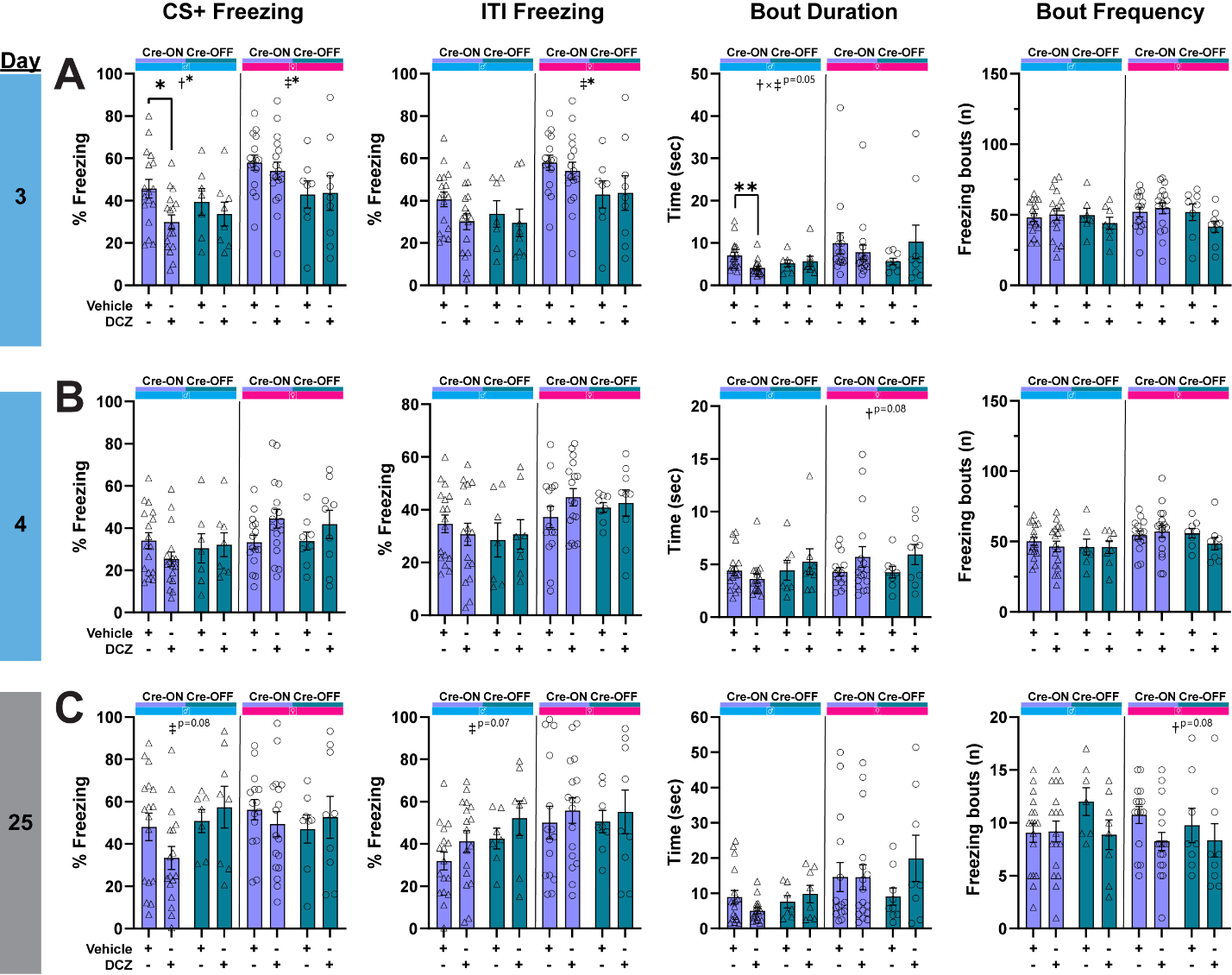

**Supplemental figure 2.** Analysis of averaged freezing behavior in male and female TRAP2^+/-^ mice following chemogenetic excitation of the BLA^MDMA^ ensemble (Cre-ON Vehicle: n = 17 M, 15 F; Cre-ON DCZ: n = 17 M, 17 F) or anti-ensemble (Cre-OFF Vehicle: n = 7 M, 8 F; Cre-OFF DCZ: n = 8 M, 9 F). (**A**) Main effects of acute DCZ (F_(1,45)_ = 4.650, *p* = 0.0364) and ensemble (F_(1,45)_ = 5.627, *p* = 0.022) on CS-responsive freezing were detected in male and female animals, respectively, with post-hoc tests revealing a significant reduction in freezing only upon BLA^MDMA^ ensemble excitation in males. A main effect of ensemble was also detected for ITI-responsive freezing in females (F_(1,45)_ = 5.888, *p* = 0.0193), and pairwise comparisons showed that DCZ administration selectively decreased freezing bout duration in males. No enduring differences in freezing parameters were detected for males or females upon (**B**) extinction testing or (**C**) fear renewal. Abbreviations: CS, conditioned stimulus; ITI, intertrial interval. Data were analyzed by two-way ANOVA and Bonferroni-corrected pairwise comparisons, with males (triangles) and females (circles) analyzed separately. Data are shown as the mean ± SEM and derived from results presented in Figure 3C–F. Sexes were analyzed separately for each manipulation. Statistical significance is indicated by *p < 0.05, **p < 0.01, ***p < 0.001, ****p < 0.0001 for pairwise comparisons (bracketed, Bonferroni-corrected *post-hoc* tests), ^†^main effect of DCZ, ^‡^main effect of virus-type, ^×^interaction; any effect with p > 0.1 is noted.

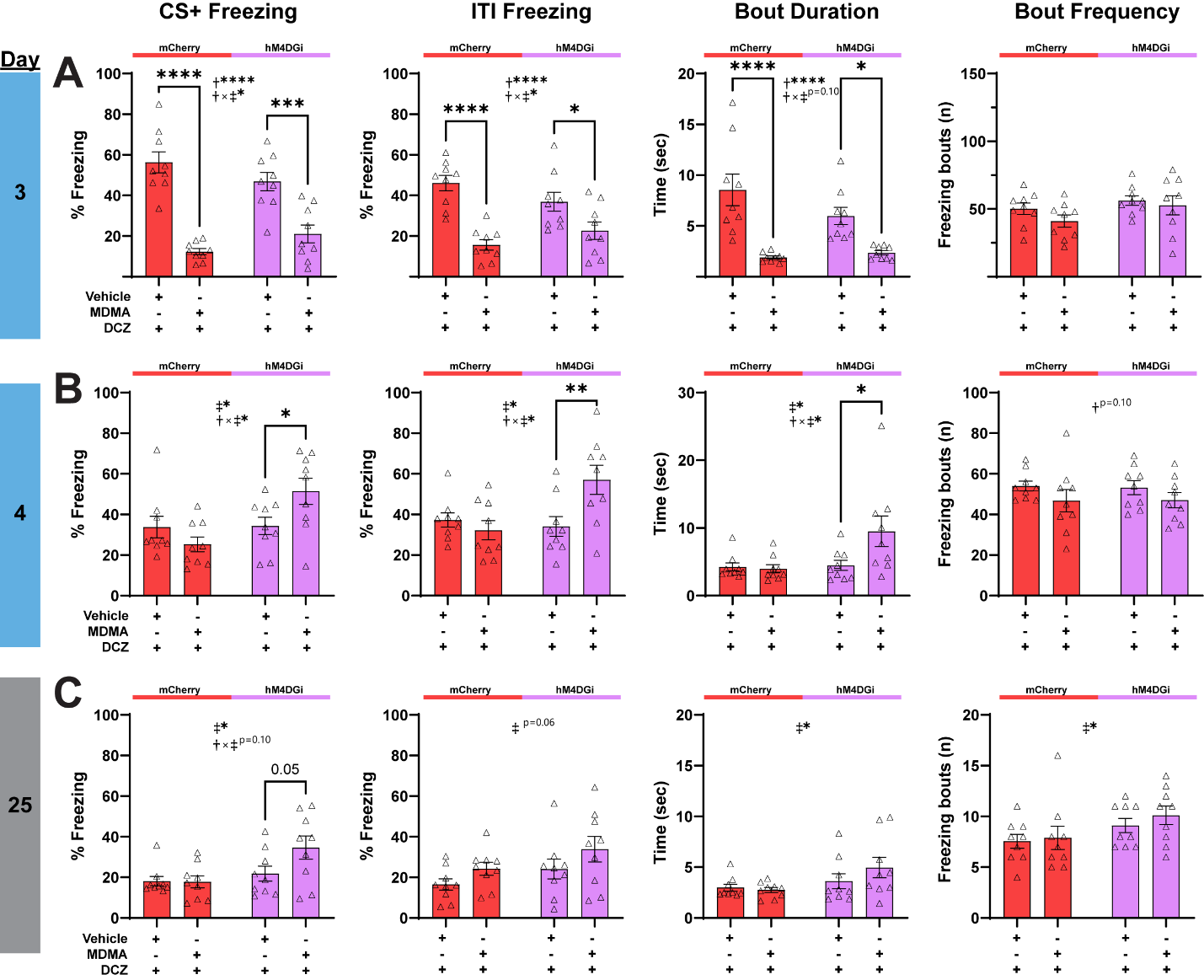

**Supplemental figure 3.** Analysis of averaged freezing behavior in male TRAP2^+/-^ mice following chemogenetic inhibition of the BLA^MDMA^ ensemble (n = 9/group). (**A**) Chemogenetic inhibition of BLA^MDMA^ neurons blunted the acute effects of MDMA on CS and ITI-responsive freezing (MDMA × Virus F_(1,32)_ = 4.783, *p* = 0.0362 and F_(1,32)_ = 4.290, *p* = 0.0465, respectively). (**B**) Extinction testing 24-hours after injection revealed that combined MDMA administration and BLA^MDMA^ ensemble inhibition impaired fear extinction retention, fear generalization, and increased freezing bout duration (MDMA × Virus F_(1,32)_ = 6.454, *p* = 0.0161, F_(1,32)_ = 7.220, *p* = 0.0113, and F_(1,32)_ = 4.339, *p* = 0.0453, respectively). (**C**) Combined MDMA administration and BLA^MDMA^ ensemble inhibition tended to increase CS-responsive freezing upon fear renewal testing in the acquisition context (*t*_(32)_ = 2.328, *p* = .0528). Abbreviations: CS, conditioned stimulus; ITI, intertrial interval. Data were analyzed by two-way ANOVA and Bonferroni-corrected pairwise comparisons; individual data points are shown as triangles for each metric. Data are shown as the mean ± SEM and derived from results presented in Figure 3G. Statistical significance is indicated by *p < 0.05, **p < 0.01, ***p < 0.001, ****p < 0.0001 for pairwise comparisons (bracketed, Bonferroni-corrected *post-hoc* tests), ^†^main effect of MDMA, ^‡^main effect of virus-type, ^×^interaction; any effect with p > 0.1 is noted.

**Table S1: Statistical summary for data represented in Figures 1-3 and Supplemental Figures 1-3.**

**Table S2: Cluster volumes, locations, and regional composition (related to Figure 1).** Asterisks in this Excel file indicate significance from *post hoc* unpaired t-tests for clusters detected through brain-wide mapping of c-Fos following MDMA administration in **Figure 1C–F**. Clusters were identified from the MDMA > saline voxel-wise contrast following FDR correction (q < 0.05) and grouped by anatomical hierarchy. For each cluster, the top 4 component subregions are shown (subregions collapsed into parent regions as needed). Total cluster volume is presented as mm^3^. The center of gravity (CoG) is presented as x,y,z voxel coordinates in the 30 µm CCFv3 atlas used in this paper. Percentages represent the proportion of total cluster volume a brain region occupies. Cells are color-coded to region-specific RGB values from the CCFv3. Ventricles, white matter, the olfactory bulb, and undefined regions were excluded. a = anterior; bfd = barrel field; d = dorsal; mo = molecular layer; p = primary; l = lateral; ll = lower limb; s = secondary; v = ventral; sg = granular cell layer; po = polymorph layer; white text = other. **p* < 0.05, ** p < 0.01, ***p < 0.001, ****p < 0.0001.
